# Glyph Discrimination and Keyword Ranking for Chinese reading EEG under Controlled Linguistic Priors

**DOI:** 10.64898/2026.12.02.770430

**Authors:** Xiao Zheng, Chong Li, Tao Zhang

## Abstract

Electroencephalography (EEG) decoding during naturalistic Chinese reading is easily inflated by character frequency, word frequency, contextual and book-style priors, so apparent performance need not reflect the contribution of the current EEG-text correspondence. This study presents a dual-granularity evaluation framework for glyph discrimination and keyword ranking that separates random reference, linguistic-prior reference and genuine EEG increment through frequency matching, subject-by-book stratification, real-versus-mismatched EEG contrasts and cross-book testing. Experiments show that full-vocabulary glyph classification is driven mainly by high-frequency character priors; once character frequency is controlled, stable nonlinear glyph signals remain and generalize across subjects. For keyword ranking, binary cross-entropy with a pairwise margin loss raises ranking scores without producing consistent row-level EEG evidence, whereas a multi-positive InfoNCE objective with dynamic hard negatives improves ranking metrics and the real-EEG increment in the same direction. Under cross-book conditions, the proposed method remains above the random reference but below frequency and context baselines. Stratified analysis locates the disadvantage in high-frequency labels, while the fused score is significantly better than the frequency baseline in the low- and middle-frequency strata, which cover 67.4% of evaluable rows. Expanding the training-only keyword vocabulary from 485 to 1,477 words raises test coverage from 23.32% to 36.49% and preserves significant real-versus-mismatched contrasts across all three seeds, although the fused score remains below the frequency baseline. The contribution is therefore a framework for organizing evidence under prior control and a ranking objective that makes EEG evidence visible, rather than automatic transfer of glyph information to keyword tasks.

## 1. Introduction

Electroencephalography (EEG) is non-invasive, relatively low-cost and offers high temporal resolution, which makes it an important signal source for studies of language processing and brain-computer interfaces (BCIs) ^[1]^. The ChineseEEG dataset provides high-density EEG, text and time-aligned annotations from ten subjects during naturalistic Chinese reading, offering a data foundation for analysing the neural signals ^[2,3]^.

Existing EEG-to-text studies rely mainly on discrete representations, contrastive learning and pretrained language models to achieve open-vocabulary generation or semantic alignment ^[4]^. Such studies report generation metrics or closed-set accuracy, yet noise-based controls reveal that some models attain comparable performance on random inputs and real EEG, and that linguistic priors together with teacher forcing can further amplify this apparent capability ^[5]^. A strong aggregate score therefore does not by itself establish that a model uses the neural input present at the current moment ^[6]^.

The evaluation of Chinese-reading EEG presents two further specific challenges ^[7,8]^. First, full-vocabulary character classification can exploit the highly skewed natural character-frequency distribution: a model biased toward a small set of frequent characters can achieve decent performance without relying on glyph information within the current character window ^[9,10]^. Second, keyword ranking can exploit word frequency, preceding context, and book style to boost label ranking average precision (LRAP) without demonstrating that this improvement arises from the EEG of the current row ^[11]^. When training and test texts are drawn from the same book, overlaps in subject matter, proper nouns, and writing style further blur this distinction ^[12,13]^.

Accordingly, we reformulate the research question from “how to improve decoding performance” to two auditable questions: after linguistic priors are explicitly controlled, what conclusions can the glyph and keyword levels of granularity each support, and what training objective is required for a score gain to correspond to a genuine EEG increment? To answer these questions, we organize the experiments along four levels of evidence: identification of linguistic-prior contamination, frequency-controlled glyph evidence, the effect of the ranking objective, and the boundary of cross-book generalization.

The contributions are as follows.

1. We construct a dual-granularity evaluation framework for Chinese reading EEG with controlled linguistic priors, integrating frequency matching, subject and book stratification, real-versus-mismatched EEG contrasts, held-out subjects and cross-book coverage into one auditable evidence chain.
2. We establish two positive findings: after frequency control, stable, nonlinear and cross-subject-common glyph signals remain decodable, and the hard-negative contrastive objective makes ranking metrics and row-level EEG evidence improve in the same direction.
3. We delineate two capability boundaries: glyph pretraining yields no transfer benefit to the keyword model, and overall cross-book ranking remains dominated by linguistic priors, with residual neural signals confined to prior-weak label regions.

## 2. Related work

### 2.1 Representation learning and generation in EEG-to-text

DeWave converts EEG into discrete representations through quantized variational encoding and aligns them with a pretrained language model, representative of the open-vocabulary generation route ^[14]^. BELT aligns EEG and language representations with a discrete Conformer and natural-language supervision, covering word-level, sentence-level and affective tasks ^[4]^. The LLM-guiding approach reranks large-language-model candidates using word-level EEG and semantic similarity to reduce the language bias induced by teacher forcing ^[15]^. These studies focus on open-vocabulary generation and cross-modal representation learning, and differ from our closed-set glyph discrimination and keyword ranking in both output space and evaluation target ^[16]^. We do not pursue sentence generation; instead, every reported score gain must pass the neural-input control test.

### 2.2 Chinese reading EEG decoding

CCSUMSP approaches cross-subject Chinese decoding through unified topology, multimodal semantic pretraining and dynamic brain-region decoding ^[17]^. EEG2TEXT-CN explores open-vocabulary Chinese sentence generation on ChineseEEG ^[18]^. Neuro-SPO formulates keyword decoding as continuous representation learning and ranking, and serves as the direct external baseline for our keyword task ^[19]^. Relative to these studies, we decompose the contributions of character frequency, context, book style, mismatched inputs and closed-vocabulary coverage, and incorporate these factors into the interpretation of results rather than leaving them as residual error terms ^[20]^.

### 2.3 Signal validity and granularity evaluation

Noise controls and teacher-forcing-free evaluation reveal the risk that generative models may draw on linguistic priors instead of genuine neural signals ^[5,21]^. Inspired by the limitations of BLEU, signal-grounded frameworks have explored evaluation alternatives to generation-centric metrics ^[22]^. Hierarchical decoding work organize classification tasks with semantic ontologies and show that the level of semantic abstraction affects EEG decoding performance ^[23]^. Our focus is the two granularities of Chinese glyphs and keywords, rather than abstraction levels within a concept ontology ^[24,25]^. The two tasks share an evaluation framework and an encoder structure, but neither glyph outputs nor pretrained weights are assumed to transfer serially into the keyword task; whether a transfer benefit exists is tested by a dedicated control experiment ^[26,27]^.

## 3. Dataset and task definitions

### 3.1 Data source and input representations

We use the naturalistic reading data of *The Little Prince* and *Dream of the Wolf* in ChineseEEG, involving ten subjects. The raw signals were preprocessed by the dataset provider, and the model input is 128-channel EEG sampled at 250 Hz ^[28,29]^.

We use two input representations at distinct temporal scales. The character-window input is a short EEG segment from 200 ms before to 500 ms after the theoretical onset of a single character, with dimensions 128 × 175; at most nine valid character windows are retained per line and shorter lines are padded, and this input serves glyph discrimination. The whole-line input corresponds to approximately 3.52 s of continuous EEG for one line of text, with tensor dimensions 128 × 880, and serves keyword ranking. In short, the character window captures the glyph information present in the EEG within the 700 ms around one character, whereas the whole-line input encodes which keywords correspond to the reading process of an entire sentence.

We run the official open-source alignment script of the dataset and derive the theoretical onset of each character from the per-line event markers and the fixed single-character highlight duration of 0.35 s used by the paradigm. Because these timestamps are not hardware-synchronized per-character triggers, the resulting limitation is revisited in Section 6.2. A joint sample further contains the character class, the multi-hot keyword labels, the embedding of the current line of text and the embedding of the preceding line; text embeddings are 1,024-dimensional outputs of the frozen Qwen3-Embedding-0.6B model.

### 3.2 Three data splits

Three functionally different splits are used, all fixed before the experiments and kept unchanged during training.

The first is the within-book unseen-text split. Training, validation and test rows all come from the two books, and their content-based hash identifiers are pairwise disjoint; the three sets contain 85,232, 10,667 and 10,712 rows, respectively. This split supports glyph-model training and frequency-matched evaluation, and tests generalization to unseen text drawn from books already seen during training.

The second is the cross-book split. The 18,313 training rows and 2,034 validation rows all come from *The Little Prince*, while the 86,094 test rows all come from *Dream of the Wolf*, and the test book participates in neither training nor validation. This split simulates a completely unseen book. After filtering with the keyword vocabulary built solely from training text (construction in Section 3.3.2) and its labelling rule, 20,079 test rows carry valid keyword labels, corresponding to a coverage of 23.32%; keyword LRAP is computed only on this subset and is not extrapolated to the whole test book. The test set contains more rows than the training set because the raw reading corpus of *Dream of the Wolf* is longer, not because of information leakage.

The third is the held-out-subject split. All data of one subject are isolated as a validation fold while the other nine subjects are used for training, and the text domain matches the training set. This split tests transfer to a new subject on matched text and is not equivalent to new-text generalization.

### 3.3 Character and keyword vocabularies

Glyph discrimination and keyword ranking correspond to different output spaces and use separate character and keyword vocabularies. Both are computed only from the training text of the corresponding split; texts of the test book and the test subject do not enter vocabulary construction.

#### 3.3.1 Character vocabulary construction

The character vocabulary is built without word segmentation by scanning the training text character by character. Only Han characters in the CJK Unified Ideographs range are retained; their frequencies are counted, sorted lexicographically and numbered, with an additional padding slot and an out-of-vocabulary class. The numbers of glyph output classes are therefore 2,977, 1,441 and 2,972 for the within-book, cross-book and held-out-subject splits, respectively. Character-window labels are given by the Han character at the corresponding onset, and non-Han characters do not form glyph training samples.

#### 3.3.2 Keyword vocabulary construction

The keyword vocabulary is built in six steps, and every statistic uses training text only.

1. Candidate extraction. The part-of-speech module of the jieba segmentation library (jieba.posseg) segments and tags each training line. Only content words whose tags begin with noun, verb or adjective and whose length is at least two Han characters are retained; single-character words, punctuation, digits and Latin characters are excluded.
2. Frequency filtering. The document frequency of each candidate, namely the number of training rows in which it occurs, is counted, with repeated occurrences in one row counted once. Candidates below a preset document-frequency threshold are removed to eliminate words that appear only sporadically and to ensure sufficient training samples per keyword.
3. TF-IDF scoring. Term frequency-inverse document frequency (TF-IDF) treats each training row as one document. Let *N*_train_ be the number of training rows and *df_w_* the number of training rows containing word w. The inverse document frequency of w is given by Eq. (1).

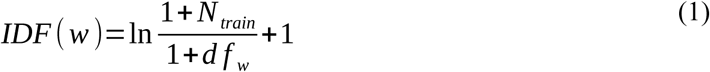 The term frequency TF(w,l), namely the number of occurrences of w in row l, is multiplied by the inverse document frequency to obtain the TF-IDF weight in that row, as in Eq. (2).

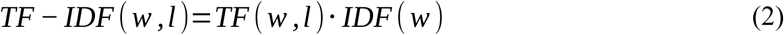 After L2 normalization of the per-row TF-IDF vectors, the TF-IDF channel score of word w is its average over all training rows, computed by Eq. (3).

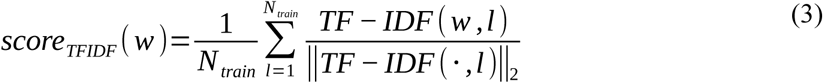
4. TextRank scoring. All training rows are concatenated into one text and a graph is built with a five-word co-occurrence window: each word is connected to the two preceding and two following words within the same sentence, and the edge weight *w_ij_* is the co-occurrence count. With damping coefficient d = 0.85, the importance of node *v_i_* is computed by PageRank-style iteration, and the converged value is the TextRank score of the word, as in Eq. (4).

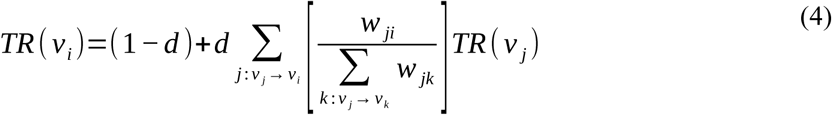 Candidates receiving no score are set to zero.
5. Equal-weight fusion and semantic deduplication. The TF-IDF and TextRank scores are each divided by their maximum for normalization and fused with equal weights of 0.5 and 0.5; the highest-ranked candidates enter semantic deduplication. The frozen Qwen3-Embedding-0.6B model computes word embeddings, and candidates are selected one at a time by maximal marginal relevance (MMR); the selection criterion for candidate w is given by Eq. (5).

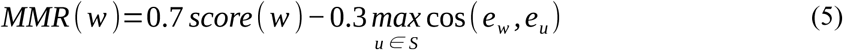 Here S is the set of already selected words and *e_w_* the embedding of w. The parameter *λ* = 0.7 trades keyword quality against semantic redundancy and prevents near-synonyms from occupying slots.
6. Row-wise labelling. Once the vocabulary is fixed, every training, validation and test row is segmented again with the same vocabulary; the matched words are deduplicated to form the multi-hot label of that row, which is a 0/1 vector whose length equals the vocabulary size. This step only annotates rows and introduces no new statistics, so validation and test texts contribute no vocabulary statistic.

For the cross-book split, whose training text comes only from *The Little Prince*, a frequency threshold of 14 yields 485 qualified candidates, below the vocabulary capacity; all are retained and form the keyword vocabulary of the main experiment. To examine how vocabulary coverage affects the cross-book conclusion, two training-only expanded vocabularies of 972 and 1,477 words are built with lower thresholds, and the associated experiments are reported in Section 5.6.

The cross-book split adopts the same top-2 labelling rule as the external baseline Neuro-SPO: at most two keyword labels are retained per row; when the original annotation is empty, the text is split into adjacent two-character fragments, and at most two in-vocabulary fragments are added, ordered by frequency and first occurrence; rows that still lack valid labels are removed.

### 3.4 Task definitions

The glyph discrimination task takes a single character window as input and predicts the corresponding closed-set character class; the standalone glyph model is trained with plain cross-entropy. Inverse-frequency weighting and class-balanced sampling serve as diagnostic controls for whether the frequency shortcut can be removed by rebalancing, with results in Section 5.1; neither outperforms plain cross-entropy, so neither enters the final glyph configuration.

The keyword ranking task takes the whole-line EEG and its derived character-window representations as input and outputs relevance scores over a fixed keyword vocabulary. A row may contain several positive keywords, and the optimization target is to rank positives above non-positives, rather than to generate a sentence character by character.

## 4. Methods

### 4.1 Overview of the prior-controlled evaluation framework

The prior-controlled evaluation framework has four components. A decomposition principle first splits the apparent performance of any model into three auditable components: random reference, linguistic prior and genuine EEG increment (Section 4.2). Under this principle, the glyph task excludes frequency shortcuts through frequency-matched N-way discrimination and subject-by-book stratified averaging (Section 4.3), while the keyword task separates row-level neural contributions through real-versus-mismatched EEG contrasts and coverage reporting (Section 4.4). Metric definitions, bootstrap confidence intervals and freezing rules are unified in Section 4.5, and the overall structure of the framework is shown in Fig. 1.

**Fig. 1.**
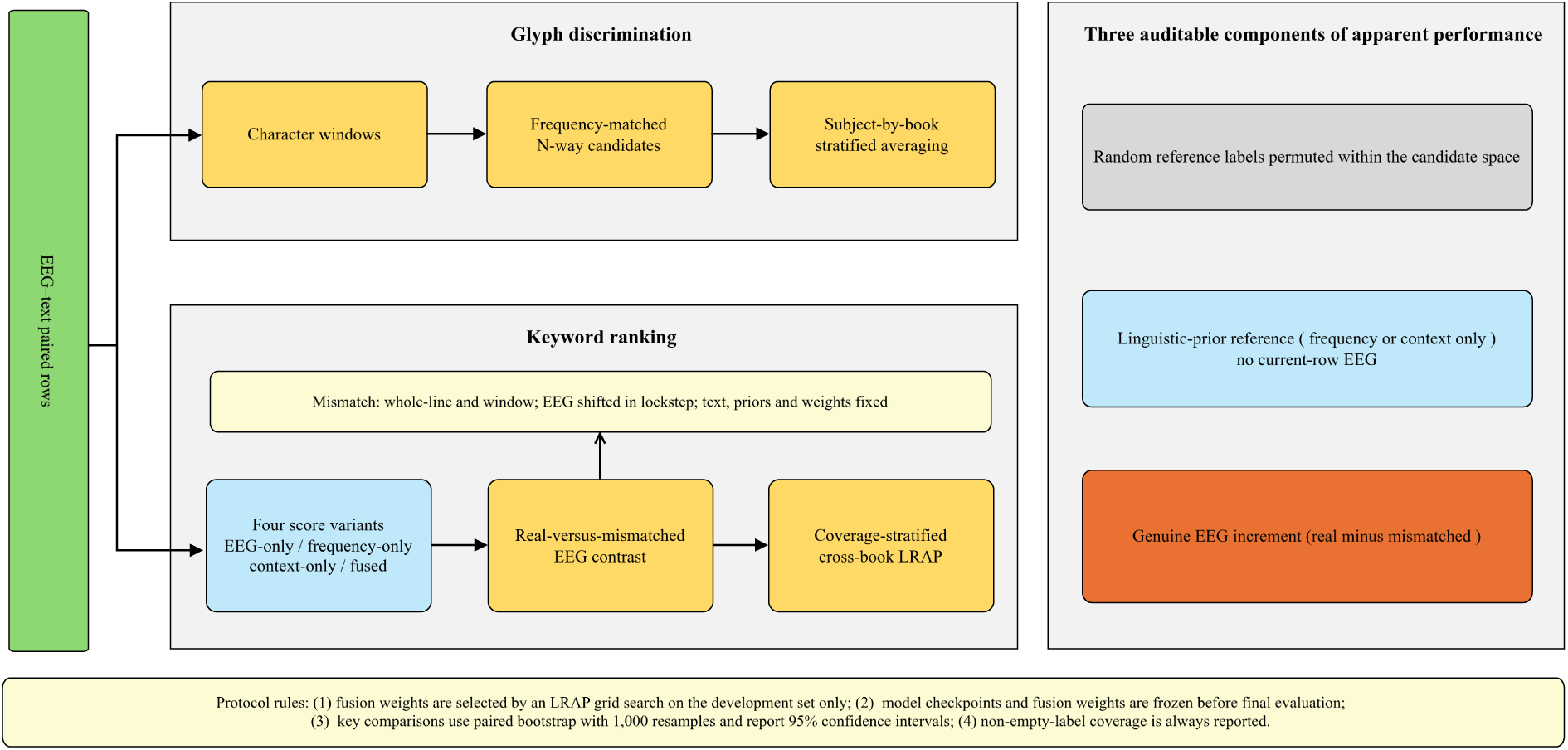
Linguistic-prior-controlled evaluation protocol.

### 4.2 Three-component decomposition of apparent performance

Any evaluation result is decomposed into three auditable components. The first is the random reference, namely the expected performance when labels are permuted within the candidate space (also called chance level), which confirms that a result is above random. The second is the linguistic-prior reference, namely the performance attainable without the EEG of the current row, using only training-set word frequency or preceding context; it delineates how much of a result is attributable to general language regularities. The frequency bias is a prior score derived solely from keyword occurrence counts in the training set through log transformation and standardization, and its construction is specified in Section 4.6.3.1. The third component is the real-versus-mismatched EEG increment: with the row text, keyword labels, frequency bias and inference fusion weights all fixed, the EEG is permuted within the batch, and the difference between the real and mismatched scores is the incremental contribution of the current row’s EEG. The labels are the in-vocabulary keywords matched by the row text, represented as a 0/1 multi-hot vector; the fusion weights are the coefficients of the frequency and context terms in the inference scoring formula, selected on the development set and then frozen, and they are distinct from the equal TF-IDF/TextRank fusion used in vocabulary construction (Eq. (9) gives the exact form). Only when all three components are considered can one determine whether the model genuinely uses the current neural input.

The glyph task excludes frequency shortcuts through frequency-matched N-way discrimination, whereas the keyword task reports four score variants, EEG-only, frequency-only, context-only and fused, and applies the real-versus-mismatched contrast to the key models. Besides LRAP, cross-book tests report non-empty-label coverage so that conclusions are not amplified on a low-coverage subset.

### 4.3 Frequency-matched glyph discrimination

Full-vocabulary classification is directly affected by natural character frequency. We therefore construct frequency-matched N-way tasks from mid-frequency characters ranked 20 to 800 by frequency: the N candidates of a task come from the same logarithmic frequency bin of width 0.3 dex. The dex (decade exponent) is a base-10 logarithmic frequency unit, where 1 dex corresponds to a tenfold frequency difference and 0.3 dex means that candidates within one bin differ in occurrence count by at most 10^0.3^, approximately a factor of 2.0. Each candidate contributes the same number of character-window samples, so all classes are perfectly balanced and the chance accuracy is exactly 1/N; we evaluate 2-, 4- and 10-way tasks.

To rule out artefacts of mixing subjects and books, N-way results are also computed within subject-by-book cross groups. The test set contains ten subjects and two books, giving 20 theoretical cross groups; one subject lacks one book, so 19 groups are formed. Each task is constructed within one subject and one book, the within-group accuracy is computed first, and the 19 group accuracies are then averaged with equal weights. This stratified metric and the pooled metric over all tasks are reported separately and do not replace each other.

### 4.4 Real-versus-mismatched contrast and coverage

The real-versus-mismatched contrast estimates the row-level EEG increment. The real condition preserves the original EEG-text correspondence. In the mismatched condition, both whole-line and character-window EEG are circularly shifted in lockstep within the same batch, while the text, keyword labels, frequency bias, context term and fusion weights remain fixed. The real score minus the mismatched score reflects the incremental contribution of the current row’s EEG rather than the total model score.

Cross-book evaluation additionally reports coverage, namely the proportion of test rows containing at least one in-vocabulary keyword label. We further audit the reasons for discarded rows and stratify evaluable rows by the training frequency of their positive labels to locate where priors and neural signals each dominate (Section 5.6).

### 4.5 Statistical criteria

Keyword ranking quality is measured by label ranking average precision (LRAP). For one row, let |P| be the number of positive keywords; the model provides a relevance ranking over all K keywords, *C_k_* denotes the cumulative number of positives among the top k positions, and the indicator 1*_k_* marks whether the k-th position holds a positive keyword. The row-level LRAP is given by Eq. (6).

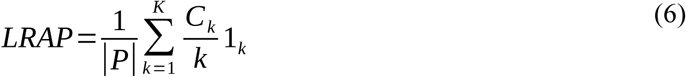

The reported value is the average over all non-empty-label rows. P@1 and P@5 are hit-rate metrics, namely the proportion of rows for which at least one true keyword appears among the top 1 or top 5 predictions. LRAP values under different vocabularies, label counts and coverage levels are not compared directly.

The decision metric for the glyph task is the accuracy of frequency-matched N-way tasks, namely the proportion of tasks for which the correct candidate is selected, written as Eq. (7).

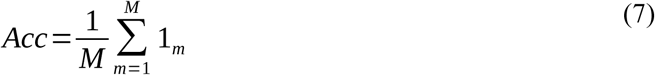

Here M is the total number of tasks and 1*_m_* indicates whether the m-th task is classified correctly. Because candidate samples are balanced, chance accuracy is exactly 1/N and no separate random baseline is needed. Subject-by-book cross-group results are first computed within groups and then averaged with equal weights (macro) over the 19 groups. Ninety-five percent confidence intervals (CIs) are obtained by bootstrap at the task level and subject level, respectively, and summaries across random seeds report sample standard deviations.

Key model comparisons use paired bootstrap with 1,000 resamples and report 95% CIs; glyph-level and subject-level summaries use bootstrap at the corresponding levels; cross-seed summaries report sample standard deviations. Model structures, checkpoints and fusion weights are all frozen after development-set selection, and the final test is not used for tuning or model selection.

### 4.6 Model architecture

#### 4.6.1 Shared encoder

The encoder consists of 12 brain-region views and a brain-region attention fusion. Each view applies a one-dimensional convolution, per-sample per-channel temporal normalization, token projection and positional encoding in sequence: the convolution has 64 channels, kernel length 15 and stride 4, and the token dimension is 128. Two 4-head Transformer encoder layers with feed-forward dimension 512 and dropout 0.1 follow, and the class-token representation is taken as the view output. The 12 views each produce a 128-dimensional representation, which are fused by attention weights determined jointly by content scores and a brain-region prior bias, and finally projected to a 512-dimensional vector.

The encoder serves as the common backbone of both tasks, and each input corresponds to one of the two tasks: character windows serve glyph discrimination and whole lines serve keyword ranking; positional embeddings are truncated to the actual token count. The three training configurations use the same encoder structure but are initialized independently, and the initialization scheme together with the EEGNet comparison is described in Section 4.7. The encoder structure and the whole-line decoding data flow are shown in Fig. 2.

**Fig. 2.**
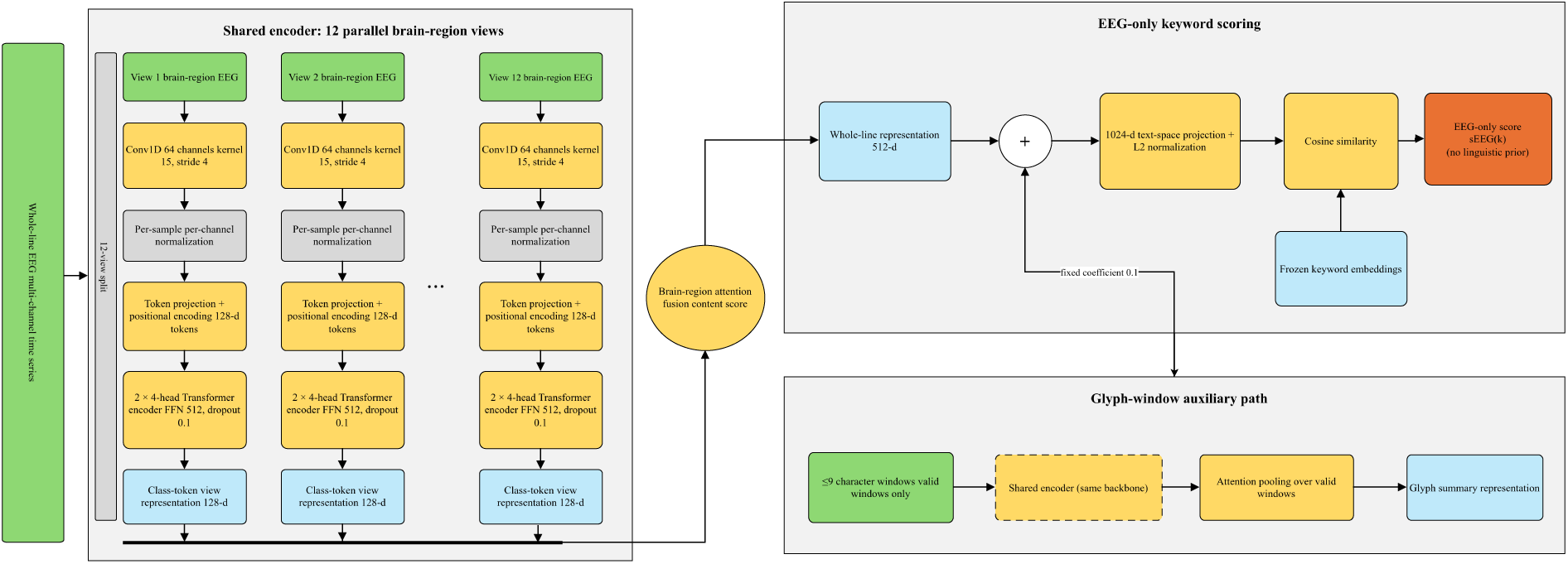
Neural forward pathway for EEG-only keyword scoring.

#### 4.6.2 Glyph discrimination model

The glyph model feeds character windows through the shared encoder to obtain a 512-dimensional representation, followed by a linear classifier that outputs character logits. Multi-class cross-entropy is applied to the T valid character windows in a row, where *q_t_* is the one-hot label of the corresponding character and *p_t_* the classifier probability; padding slots are ignored in the loss, as shown in Eq. (8).

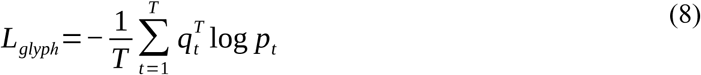

The standalone glyph model is trained with this loss alone; in the joint training of a keyword model, the same loss enters the total loss of Eq. (14) as an auxiliary term (Section 4.6.3.2) that constrains character-window representations. Inverse-frequency weighting and class-balanced sampling participate only as diagnostic controls and do not enter the final configuration, as justified in Section 5.1.

#### 4.6.3 Keyword ranking model

##### 4.6.3.1 Scoring procedure

The keyword task does not generate full sentences but outputs relevance scores over a closed keyword vocabulary. The forward pass is as follows: the whole-line EEG is encoded once into a line representation; at most nine character windows are flattened and encoded into a window sequence; attention pooling produces a valid-window summary; the glyph summary is injected into the line representation with a fixed coefficient of 0.1; the result is projected into a 1,024-dimensional text space and compared by cosine similarity with frozen keyword embeddings, yielding the EEG-only keyword score *s*_EEG_(k). This forward pass is identical in training and inference.

The complete inference score is the sum of three terms, given by Eq. (9).

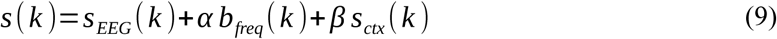

The terms are as follows. *s*_EEG_(k) is the relevance score assigned by the EEG model to keyword k. *b*_freq_(k) is the frequency bias, obtained by log transformation and standardization of the number of training rows in which k occurs, and contains no EEG information. *s*_ctx_(k) is the context term, namely the cosine similarity between the embedding of the preceding line and the embedding of k; it is zero when no preceding line exists and never uses the target text of the current line. *α* and *β* are inference-time fusion weights, selected only by an LRAP grid search on the development set and frozen before final evaluation.

Accordingly, four score variants are reported so that priors and neural contributions are auditable: EEG-only (*α* = *β* = 0, retaining *s*_EEG_), frequency-only (retaining *b*_freq_), context-only (retaining *s*_ctx_) and fused (the three terms summed with frozen weights).

##### 4.6.3.2 Loss computation

A keyword model computes four losses in one forward pass, and the total loss is their weighted sum. One is the main task loss, a ranking loss that directly corresponds to the keyword ranking target; the other three are auxiliary losses that only constrain representation spaces and do not carry the ranking target. We first present the main loss and its control variant, then the three auxiliary losses, and finally the total loss aggregating all four.

The main loss is a multi-positive InfoNCE. For each row, the current scores are treated as constants (stop-gradient), and the 64 highest-scoring non-positive keywords form a dynamic hard-negative set H; together with all positive keywords P of the row they form the candidate set C = P union H. Positives are always retained, and the negative selection itself does not back-propagate. The hard-negative mechanism is illustrated in Fig. 3, and the loss is given by Eq. (10).

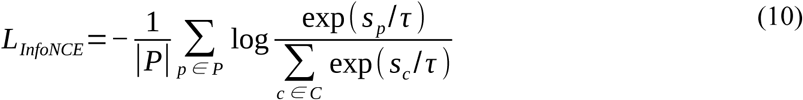

**Fig. 3.**
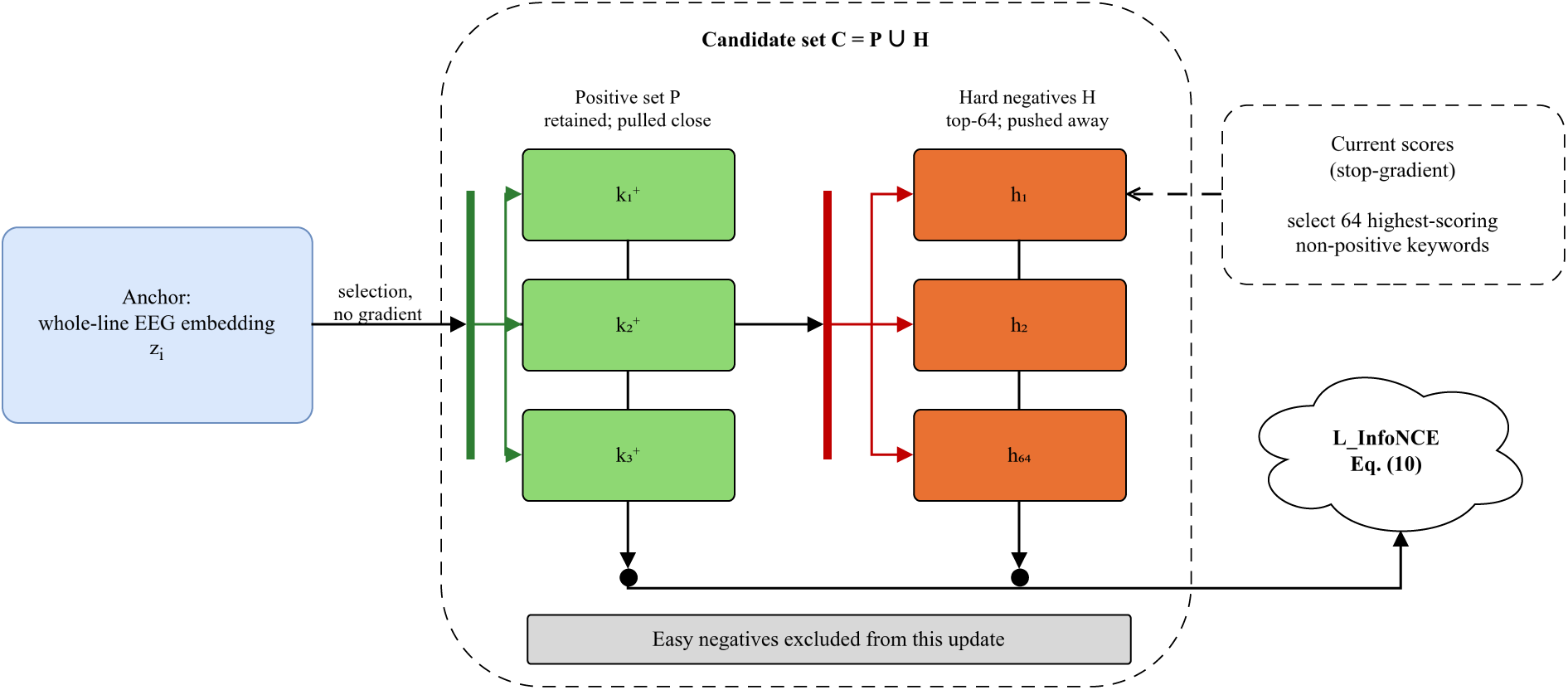
Multi-positive hard-negative InfoNCE optimization mechanism.

The temperature *τ* is 0.1, and the loss is averaged over all non-empty-label rows. This objective directly optimizes the ranking of positives relative to their main competitors and is the main source of keyword-level methodological improvement in this study.

The control model replaces the keyword loss with a combination of binary cross-entropy and pairwise margin loss, where *y_i_* in {0,1} is the label of keyword i, *s_i_* its score, and P and N are the positive and negative keyword sets of the row, as in Eq. (11).

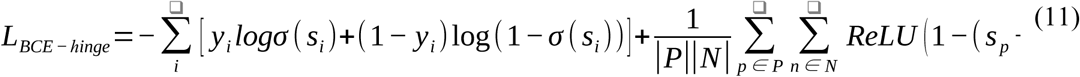

This loss is dominated by independent label fitting, with the margin term playing only a supporting role; it is used only in the control model and is mutually exclusive with InfoNCE. The difference between the two objectives is examined experimentally in Section 5.4.

There are three auxiliary losses. The first is the glyph cross-entropy *L*_glyph_ defined in Eq. (8), reused during keyword training to preserve the glyph-discriminative power of character-window representations. The second is the sentence loss: a sentence projection head maps the line representation to the text embedding space with L2 normalization, and *t_i_* is the Qwen3 embedding of the current row text, giving Eq. (12).

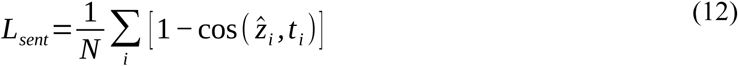

The third is the consistency loss, which projects the character-window summary *φ*(*h_i_*) into the sentence space and targets the stop-gradient sentence representation by mean squared error, as in Eq. (13).

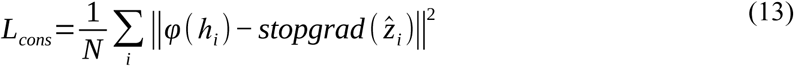

This loss constrains the representation pathway of the window summary, corresponding to the fixed-coefficient injection of the glyph summary into the line representation in Section 4.6.3.1.

The three auxiliary losses and the main task loss jointly enter the total loss. Homoscedastic uncertainty weighting coordinates the terms automatically: *s_r_* = log *σ_r_^2^* is a learnable weight parameter for each participating loss, initialized to zero, as in Eq. (14).

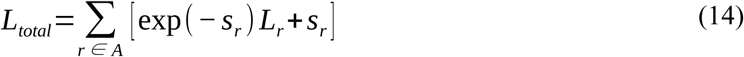

In Eq. (14), A is the set of losses participating in training, which differs by configuration. The standalone glyph model contains only *L*_glyph_. The keyword control model contains four terms, *L*_glyph_, *L*_BCE-hinge_, *L*_sent_ and *L*_cons_; the final keyword model likewise contains four terms, replacing only *L*_BCE-hinge_ by *L*_InfoNCE_ while keeping the other three. Zero initialization makes the four terms start with equal weights, and homoscedastic uncertainty adjusts them during training. The weighting mechanism only coordinates auxiliary objectives and is not treated as a standalone source of performance gain.

### 4.7 Training configuration and computational cost

All three configurations are initialized independently and share no weights with one another. The final keyword model uses a randomly initialized backbone and does not load glyph-model weights, which separates structural reuse from automatic transfer of low-level information; the latter is tested by the dedicated control in Section 5.5, and the same-task EEGNet comparison tests the relative representational advantage of the encoder structure. Training runs for 10 epochs with batch size 64 and initial learning rate 5 x 10^−4^; the backbone is frozen in the first epoch so that only heads are trained, then all parameters are unfrozen and the optimizer is rebuilt. The best checkpoint is selected by development-set LRAP, and three random seeds assess stability. For all three seeds, the development-set search selects no explicit frequency term (*α* = 0), retaining only a small context compensation.

On an idle RTX 5090, with batch size 1 and over 30 measurements, the final model has 10,068,269 total parameters and 6,918,445 active inference parameters; single-row inference latency is 9.436 +/− 0.219 ms, equivalent to 105.98 rows per second, and one training run takes 2.721 +/− 0.062 min. The efficiency statistics exclude the text encoder and data loading so that model-side cost can be checked independently.

## 5. Results

### 5.1 Overall glyph metrics mainly reflect character-frequency priors

On the within-book unseen-text test, the plain cross-entropy model reaches full-vocabulary top-1 accuracy of 4.99% and top-5 accuracy of 12.15%, yet 80.9% of its predictions concentrate on the single character “de”. After grouping characters by frequency, the measured accuracy of the highest-frequency group is 10.40%, close to the 10.14% expectation of always predicting “de”. Full-vocabulary accuracy is therefore driven mainly by frequency priors rather than the current character window, and the prediction concentration is shown in Fig. 4.

**Fig. 4.**
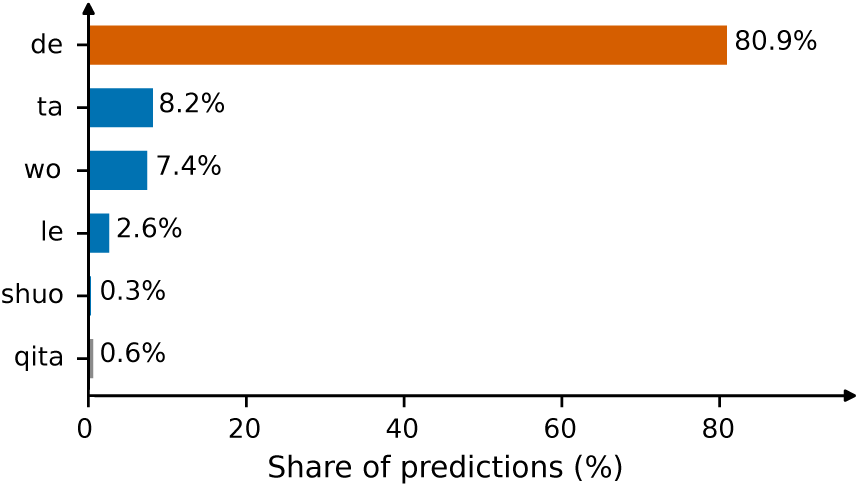
Prediction concentration in full-vocabulary glyph classification.

Two rebalancing strategies serve as diagnostic controls for whether frequency artefacts can be removed by sampling or weighting, and to rule out rebalancing in the final configuration. Inverse-frequency weighting fails to learn effective classification within a 300-step diagnostic probe, with 200-way accuracy near zero against 9.8% for plain cross-entropy under the same setting (chance level 0.5%), so it does not enter the formal comparison. Class-balanced sampling completes the formal N-way evaluation and reduces the prediction share of “de” from 80.9% to 3.7%, which removes the frequency collapse but yields lower discrimination than plain cross-entropy (Fig. 5, Table 1).

**Fig. 5.**
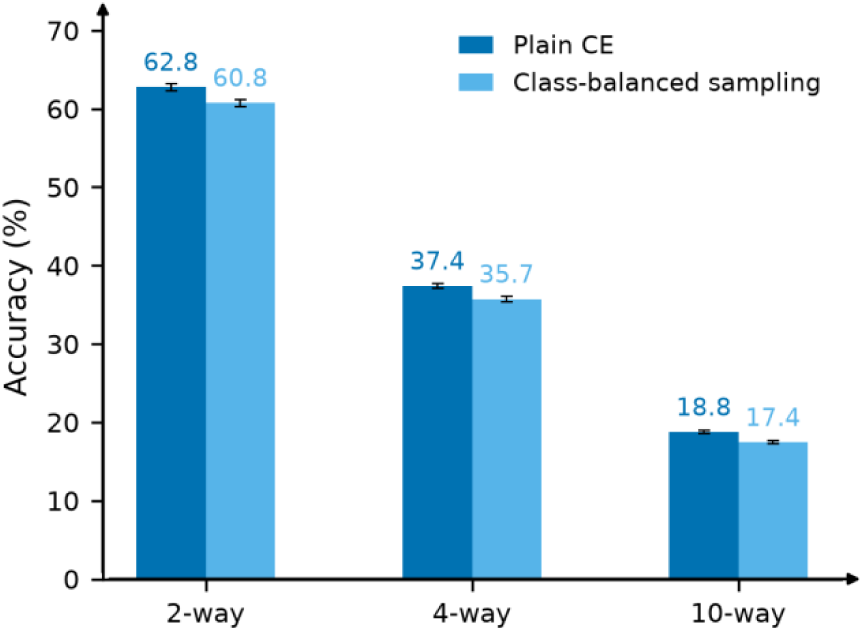
N-way comparison of class-balanced sampling and plain cross-entropy.

**Table 1.** N-way accuracy of plain cross-entropy and class-balanced sampling (%)

| **Formulation** | **2-way** | **4-way** | **10-way** |
|---|---|---|---|
| Plain cross-entropy | 62.78 [62.34, 63.22] | 37.39 [37.06, 37.71] | 18.75 [18.57, 18.94] |
| Class-balanced sampling | 60.76 [60.29, 61.20] | 35.72 [35.41, 36.06] | 17.43 [17.25, 17.62] |

Values are accuracy in percent; brackets contain 95% bootstrap confidence intervals.

Balanced sampling is 1.3 to 2.0 percentage points lower across the three levels, with non-overlapping CIs at 2-way. Because the decision metric is frequency-matched N-way discrimination rather than full-vocabulary prior recovery, the final glyph model adopts plain cross-entropy.

### 5.2 Stable glyph signals remain after frequency control

The three-seed N-way results after frequency matching are given in Table 2 and Fig. 6.

**Fig. 6.**
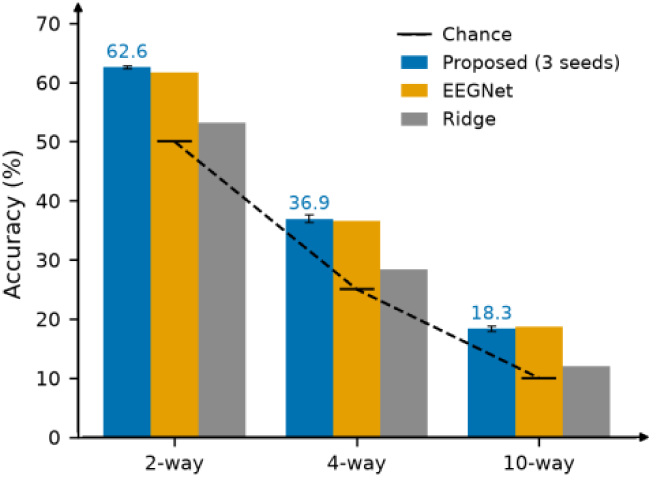
Frequency-matched N-way discrimination results.

**Table 2.** Frequency-matched N-way discrimination results.

| **Metric** | **2-way** | **4-way** | **10-way** |
|---|---|---|---|
| Proposed method, mean +/- sample SD (%) | 62.57 +/- 0.25 | 36.93 +/- 0.65 | 18.33 +/- 0.46 |
| Chance level (%) | 50 | 25 | 10 |
| Ridge-regression baseline (%) | 53.17 | 28.41 | 11.97 |

All three levels lie above chance, and the proposed method exceeds the ridge-regression baseline by 6.8 to 9.6 percentage points. Ridge regression also beats chance, indicating that the glyph signal contains a linearly extractable component, while the further gain of the proposed method supports the advantage of nonlinear representations.

On identical character windows, training texts, character vocabularies and N-way tasks, comparisons against the standard EEGNet yield 0.6172 versus 0.5942 for 2-way, 0.3656 versus 0.3395 for 4-way, and 0.1863 versus 0.1602 for 10-way; the 95% CIs of the three paired differences (our model minus EEGNet) all lie strictly above zero. After frequency control, discriminable glyph signals therefore remain, and the multi-view brain-region encoder holds a stable advantage over both the linear and the general-purpose deep baselines. EEGNet also exceeds chance at every level, so glyph decoding is not unique to the proposed structure.

### 5.3 Glyph signals are shared across subjects

The equal-weighted macro accuracies over the 19 subject-by-book cross groups are 54.58%, 30.24% and 13.95% at 2-, 4- and 10-way, and the lower CI bounds of all three lie above the corresponding chance lines. The overall glyph signal therefore survives within-group control; this conclusion does not require every cross group to be individually significant, and the gap between macro and pooled N-way is not interpreted as a confounding effect size.

For the ten held-out subjects, the zero-shot macro results are 0.5704 +/− 0.0076, 0.3233 +/− 0.0069 and 0.1587 +/− 0.0053, with all ten subjects above chance at all three levels; the population-level bootstrap lower bounds are 0.5658, 0.3190 and 0.1555. In the stratified comparison with EEGNet, the 95% CIs of the paired differences (our model minus EEGNet) lie strictly above zero under both the 19-group macro and ten-subject macro protocols and at all three difficulty levels. Together with Section 5.2, the glyph signal is genuine, nonlinear and shared across subjects; the three zero-shot cross-subject results are shown in Figs. 7-9.

**Fig. 7.**
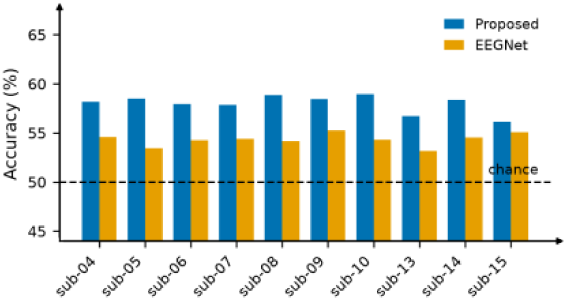
Two-class zero-shot cross-subject results.

**Fig. 8.**
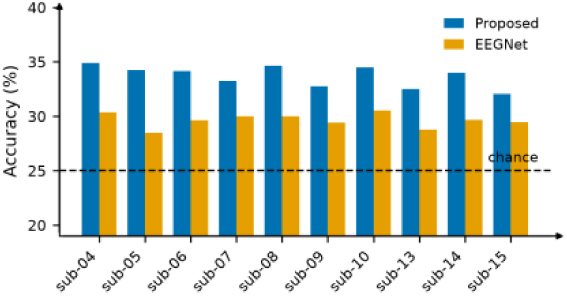
Four-class zero-shot cross-subject results.

**Fig. 9.**
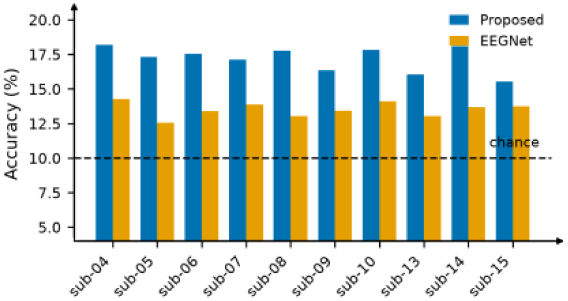
Ten-class zero-shot cross-subject results.

### 5.4 The ranking objective determines whether EEG evidence can emerge

We first examine the control loss. On the cross-book development set, the model combining binary cross-entropy with the pairwise margin loss reaches a fused LRAP of 0.1378, above the frequency reference of 0.1280; however, the real-minus-mismatched increments of the EEG-only and fused scores are only +0.0015 and +0.0005, corresponding to p = 0.394 and 0.628, neither significant. The loss improves label probabilities and overall ranking without forcing the model to distinguish the current row’s EEG from non-corresponding EEG. Keyword experiments therefore cannot declare a method effective from LRAP alone and must report the real-versus-mismatched contrast (Fig. 11).

**Fig. 10.**
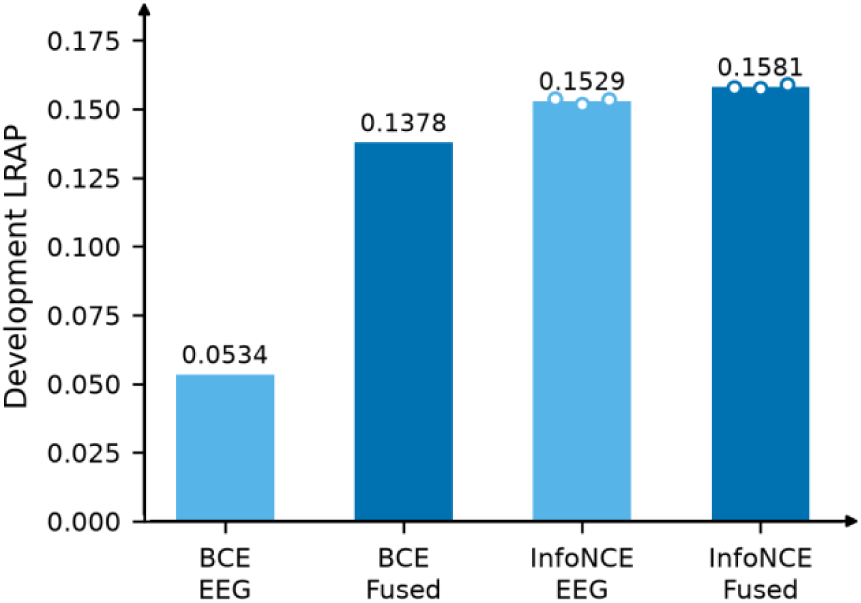
Development-set keyword LRAP under different training objectives.

**Fig. 11.**
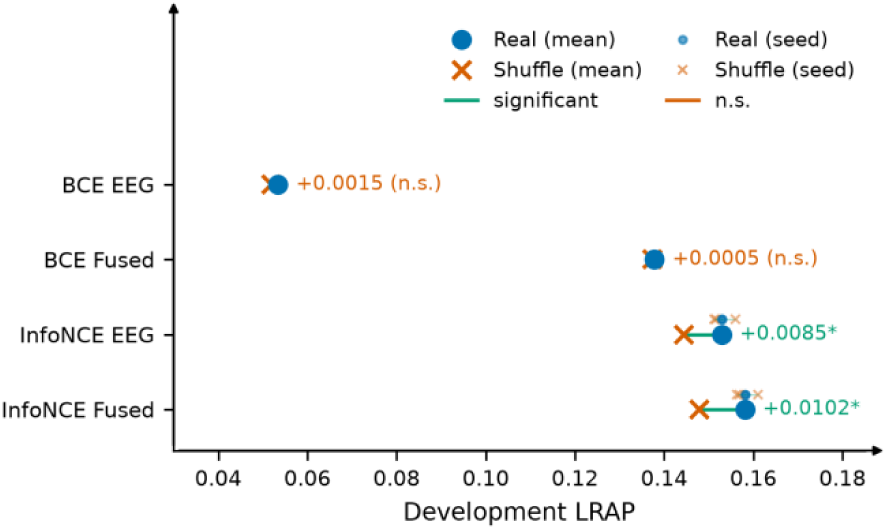
Paired development-set contrast of real and mismatched EEG.

After replacing the keyword loss with multi-positive hard-negative InfoNCE, the EEG-only real/mismatched LRAP values are 0.1425/0.1327, a difference of 0.0098 with 95% CI [0.0040, 0.0155]; the fused values are 0.1482/0.1393, a difference of 0.0089 with CI [0.0028, 0.0150]. The final development-set results over three random seeds are EEG-only LRAP 0.1529 +/− 0.0010 and fused LRAP 0.1581 +/− 0.0008; the mean real-minus-mismatched increments are +0.0085 and +0.0102, with all six seed-level CIs above zero. Ranking metrics and row-level EEG increments improve in the same direction for the first time, and the development-set LRAP of the different training objectives is shown in Fig. 10.

Structural ablations further locate the source of the gain. Removing the glyph auxiliary loss gives EEG-only/fused LRAP of 0.1389/0.1446, below the full structure; removing the sentence and consistency losses gives 0.1423/0.1469, close to the full structure. The main gain therefore comes from the contrastive ranking objective itself, while the sentence-level consistency losses contribute little.

### 5.5 Glyph pretraining does not directly improve keyword ranking

The keyword model initialized from glyph-model weights achieves EEG-only/fused development LRAP of 0.1425/0.1482, whereas the model with a randomly initialized backbone reaches 0.1537/0.1579. The paired fused improvement of the latter is 0.0096, with 95% CI [0.0029, 0.0163] and p = 0.003.

This result does not support a direct benefit of glyph pretraining for the keyword model, but it does not weaken the standalone conclusion of the glyph task. The dual-granularity relation should therefore be understood as a framework for task organization and evidence interpretation, not as an experimentally supported serial information-transfer mechanism. The final model keeps the glyph auxiliary loss but loads no glyph checkpoint.

### 5.6 Cross-book generalization boundaries: prior dominance and residual neural signals

Cross-book generalization is the final boundary to be characterized. Whether the EEG evidence established on the development set transfers to a completely unseen book is examined at five levels, each corresponding to a pre-designed control rather than a single aggregate score.

Level 1: the row-level increment holds for new subjects on matched text. In validation holding out one subject with the text domain unchanged, fused LRAP is 0.1292, above the matched frequency reference of 0.0757; the real-minus-mismatched increment is 0.00316 with 95% CI [0.00116, 0.00514] and p = 0.002. This supports row-level EEG contributions for new subjects on matched text but does not license inference about new-text generalization (Fig. 12).

**Fig. 12.**
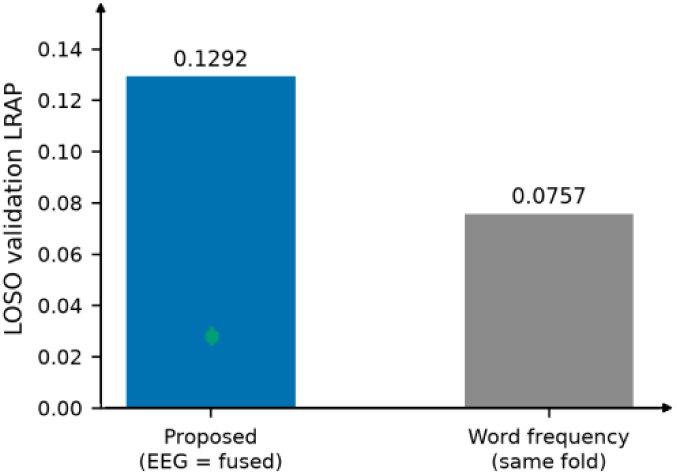
Keyword LRAP under held-out subjects on matched text.

Level 2: overall cross-book ranking is weaker than linguistic-prior baselines. On the 20,079-row non-empty-label test subset of the main 485-word vocabulary, the three-seed fused LRAP is 0.02179 +/− 0.00069, above the random reference of 0.01413 (about 1.54 times) but below word frequency at 0.02541, context at 0.02850 and the static dual-prior score of 0.02553. The paired fused-minus-frequency CIs of all three seeds are strictly negative ([−0.00487, −0.00382], [−0.00416, −0.00303] and [−0.00354, −0.00240]), ruling out seed-level fluctuation as the explanation; the cross-book LRAP comparison with the baselines is shown in Fig. 13.

**Fig. 13.**
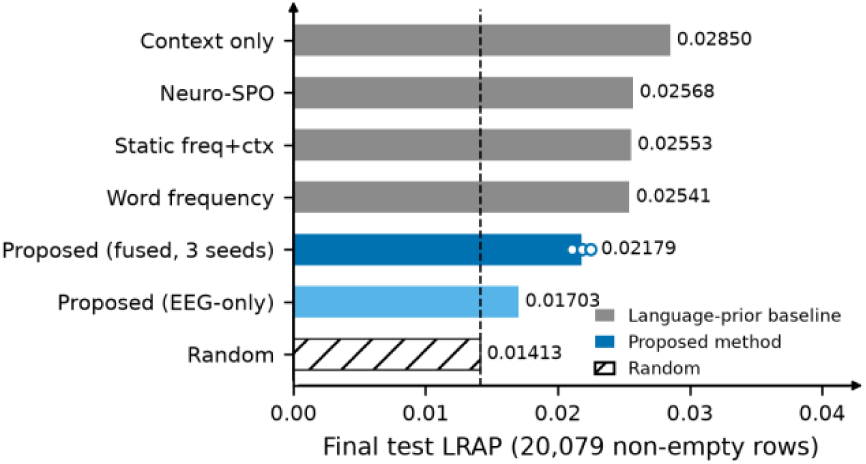
Cross-book test LRAP compared with the baselines.

Level 3: the disadvantage comes from vocabulary coverage and frequency structure rather than subject identity, and neural signals dominate in prior-weak regions. The coverage audit shows that none of the 86,094 test-book rows is discarded because a character onset is missing; all 66,015 discarded rows lack in-vocabulary keyword labels, so the low coverage is a direct consequence of training-set vocabulary design and is unrelated to signal quality. To locate where priors and neural signals each dominate, evaluable rows are stratified into low-, middle- and high-frequency layers by the training frequency of their positive labels, as shown in Table 3.

**Table 3.** Stratified cross-book test results by label frequency layer.

| **Label freq. layer** | **Rows** | **EEG-only** | **Freq-only** | **Fused** | **EEG win(%)** | **Fused - Freq[95% CI]** |
|---|---|---|---|---|---|---|
| Low | 6,849 | 0.0071 | 0.0036 | 0.0137 | 79.3 | +0.01004<br>[+0.00957, +0.01049] |
| Middle | 6,685 | 0.0089 | 0.0075 | 0.0137 | 52.2 | +0.00623<br>[+0.00578, +0.00667] |
| High | 6,545 | 0.0357 | 0.0665 | 0.0385 | 20.7 | -0.02795<br>[-0.02937, -0.02660] |

The last column is the paired bootstrap result of the fused score minus the frequency score; brackets contain 95% confidence intervals.

The low and middle layers together contain 13,534 rows, 67.4% of evaluable rows, and fused-minus-frequency is +0.00816 with 95% CI [+0.00784, +0.00848], significantly positive. The overall disadvantage is driven entirely by the high-frequency layer, which accounts for one third of the rows and where the frequency prior is already precise. The cross-book negative result therefore does not indicate an absence of EEG signal; rather, it reflects a stratified complementarity of the two information sources: priors dominate high-frequency labels, while neural signals dominate where priors fail.

Level 4: vocabulary expansion raises coverage and preserves neural evidence without changing the prior-dominated pattern. To rule out the explanation that the negative result is only an artefact of a small vocabulary, two training-only expanded vocabularies of 972 and 1,477 words are built with the same construction recipe as the main vocabulary and strictly nested within it, and complete three-seed training and frozen evaluation are repeated. Test coverage rises from 23.32% to 30.58% (26,330 rows) and 36.49% (31,412 rows). Under the 1,477-word protocol, the real-versus-mismatched contrast is significant for all three seeds and for both EEG-only and fused scores (all six p-values below 0.05), showing that row-level EEG evidence survives the broader evaluation coverage; fused-minus-frequency remains significantly negative for all three seeds (about −0.0030 to −0.0034). The intermediate 972-word protocol points in the same direction with weaker evidence and is reported in the supplementary material. Because candidate spaces and random expectations differ across vocabulary protocols, absolute LRAP values are not compared across protocols; only within-protocol directions, CIs and significance are compared.

Level 5: head-to-head control against the external baseline. On the same 20,079-row subset with the main vocabulary, our in-task reproduction of Neuro-SPO reaches test LRAP of 0.02568, almost equal to the frequency reference of 0.02541. Under the same mismatched control, its real-minus-mismatched increment is only +0.00019, the mismatched condition retains 99.26% of the original score, and the median cosine similarity between real and mismatched logits is 0.969, indicating that its cross-book score hardly depends on the row-level EEG-text correspondence. Under the same protocol, our mean real-minus-mismatched increments are +0.00027 (EEG-only) and +0.00028 (fused), with one and two of the three seeds reaching p < 0.05; the evidence is likewise weak but consistently positive. On the development set, our fused LRAP of 0.1581 +/− 0.0008 is higher than 0.1459 for Neuro-SPO, although the latter shows a larger development-set real-minus-mismatched increment; our total test score is lower. These differences do not support overall superiority over Neuro-SPO under cross-book conditions and do not constitute state-of-the-art evidence. The value of the control is to show that the cross-book scores of both models are mainly supported by priors, while the testable residual neural signal is slightly stronger for our method.

Taken together, the five levels of evidence show that same-text gains for new subjects do not convert into strong cross-book generalization. The main cross-book obstacle is text distribution shift caused by book themes, proper nouns and vocabulary coverage rather than subject identity. Under the shifted conditions, our method retains a testable but weak row-level neural signal and dominates stably in prior-weak label regions, while robust overall cross-book ranking remains unrealized.

## 6. Discussion and conclusion

### 6.1 Interpretation of findings

#### 6.1.1 Dual granularity is an evaluation design, not a verified serial information transfer

The glyph experiments show that stable glyph information remains observable after frequency control, yet the keyword model with a randomly initialized backbone significantly outperforms the model loaded with glyph weights. Low-level decodability and high-level task transfer are therefore not the same problem. The value of the dual-granularity framework lies in organizing tasks, controls and evidence interpretation: the two granularities share an encoder structure and evaluation discipline but share no weights and require no serial information flow. Describing dual granularity as a serial pipeline would overstate what the experiments support.

#### 6.1.2 The main methodological gain comes from the ranking objective, not prior compensation

Frequency and context fusion can raise LRAP while retaining strong prior dependence, as the negative result of the binary cross-entropy control illustrates. The hard-negative contrastive objective changes what is optimized: the model must separate the positive keywords of the current row from their most confusing competitors, which jointly raises LRAP and the real-minus-mismatched increment on the development set. None of the three seeds selects an explicit frequency term, further indicating that the main gain comes from the ranking objective itself. Inference-time fusion weights are selected only by the development-set grid and then frozen, so prior compensation never touches test information.

#### 6.1.3 Distribution shift remains the main obstacle to cross-book decoding

The development set, held-out-subject validation and cross-book test correspond to three different generalization conditions: within-book in-distribution ranking, new-subject matched-text transfer, and an unseen book. Performance degrades along this order, and cross-book results fall below frequency and context, suggesting that distribution shift in book themes, proper nouns, vocabulary coverage and writing style is the main limitation. The external baseline also only approaches frequency level on the same low-coverage subset, so the problem is not specific to one model. Vocabulary expansion further shows that enlarging a closed vocabulary can raise coverage and preserve neural evidence without changing the prior-dominated overall pattern. Although validated only on ChineseEEG, the framework relies on generic priors and EEG contrasts rather than dataset-specific features, and should in principle apply to other naturalistic reading EEG datasets once frequency matching and coverage controls are rebuilt for the new corpus. Future work should prioritize open-vocabulary modelling, cross-book semantic normalization and explicit distribution-shift modelling rather than further increasing encoder capacity.

### 6.2 Limitations

First, the main cross-book protocol covers only 23.32% of non-empty-label rows, and the expanded vocabulary raises this to 36.49%; neither allows extrapolation to the whole test book, and filtering out-of-vocabulary labels may alter the difficulty composition of the samples. Second, the held-out-subject keyword experiment validates only one subject on matched text and is not equivalent to a complete cross-subject analysis.

Third, glyph N-way tasks mainly cover mid-frequency characters ranked 20 to 800 and do not represent recognition of the full long tail; character onsets are derived from reading rhythm rather than hardware triggers, so long-line truncation and alignment errors may degrade character-window quality. Fourth, the real-minus-mismatched increments under cross-book conditions are small in magnitude and significant only for some random seeds, and we describe them as weak neural signals rather than practical ranking capability. Finally, the tasks are limited to closed-set glyph discrimination and keyword ranking and provide no evidence for open-vocabulary sentence generation or clinical communication.

### 6.3 Conclusions

This study addresses whether a score improvement in Chinese reading EEG decoding equals the use of neural input. A dual-granularity evaluation framework with controlled linguistic priors and a matching hard-negative contrastive ranking objective are constructed. Three conclusions follow. First, full-vocabulary glyph classification is driven mainly by character-frequency priors, while stable, nonlinear and cross-subject-common glyph signals remain once character frequency is controlled. Second, the keyword-level gain comes from the multi-positive contrastive objective with dynamic hard negatives, which makes ranking metrics and row-level EEG increments improve in the same direction; the binary cross-entropy control and glyph pretraining provide no testable row-level evidence. Third, under cross-book conditions the method stays above the random reference and dominates stably in prior-weak label regions, and neural evidence remains significant after vocabulary expansion, but overall ranking remains below linguistic-prior baselines and robust cross-book generalization is not yet achieved. The contribution is thus an auditable framework for organizing evidence, a training objective that makes EEG evidence visible, and an experimentally delineated capability boundary; open-vocabulary and distribution-shift modelling are the best-supported directions for subsequent work.

## Acknowledgements

This research was performed at the Dezhou Intelligent Equipment Research and Development Center (PT2025KJT004).

